# NF-κB-Inducing Kinase drives NF-κB signaling in macrophage responses to *Toxoplasma gondii* infection

**DOI:** 10.64898/2026.12.17.775022

**Authors:** Arne L. ten Hoeve, Antonio Barragan

## Abstract

Recent studies highlight a critical role for the non-canonical NF-κB pathway in regulating diverse aspects of immune function. The obligate intracellular protozoan *Toxoplasma gondii* activates canonical NF-κB signaling through effector proteins such as GRA15. However, its impact on non-canonical NF-κB signaling remains poorly understood. Here, we investigated NF-κB pathway activation using parasite lines deficient in GRA15. We observed significant phosphorylation of the canonical NF-κB regulator IκBα in macrophages infected with both type I and type II *T. gondii* strains, unexpectedly implicating the parasite’s MYR-dependent secretory system. Both pharmacological inhibition and CRISPR/Cas9 knockout approaches demonstrated a central role for the non-canonical NF-κB-inducing kinase (NIK). Notably, this signaling induced dendritic cell-like transcriptional programs in macrophages, which have been linked to *T. gondii* dissemination. Together, our findings suggest that unidentified *T. gondii* effectors promote NIK-dependent crosstalk between canonical and non-canonical NF-κB pathways, thereby shaping NF-κB-dependent responses in infected macrophages.

## 1 Introduction

In mammals, resistance to infections relies on immune responses driven by an interplay between multiple cell types and signaling pathways. Mononuclear phagocytes, such as macrophages, are central to these responses (Austermann et al., 2022). They sense microorganisms and communicate with other cells by secreting and responding to inflammatory mediators (Austermann et al., 2022; Rieckmann et al., 2017). As such, the NF-κB pathway crucially regulates inflammatory and immune responses (Dorrington and Fraser, 2019; Mussbacher et al., 2019). The expression of numerous cytokines, chemokines, transcription factors and receptors is tightly controlled by NF-κB signaling.

The NF-κB transcription factor family consists of c-Rel, RelA (p65) and RelB proteins that form homodimers or dimerize with p105/p50 p105/p50 (NF-κB1) or p100/p52 (NF-κB2). These transcription factors can be activated by two signaling modules, the so-called ‘canonical’ and ‘non-canonical’ pathways, in response to ligation of different receptors. In the activated canonical pathway, complexes of IκB kinases α (IKKα), β (IKKβ) and NEMO phosphorylate IκBα leading to its degradation, liberating p50-containing NF-κB transcription factor dimers. Activation of the non-canonical NF-κB pathway involves the accumulation of NF-κB-inducing kinase (NIK), which phosphorylates IKKα, resulting in the release of p52 (Sun, 2017). While the activation of canonical NF-κB is rapid and transient, activation of the non-canonical NF-κB pathway is typically slow and persistent. Non-canonical NF-κB signaling is negatively regulated by TRAF2 and TRAF3 proteins that ubiquitinate NIK under homeostatic conditions (Sun, 2017). Pathway activation with TRAF2/3 degradation leads to accumulation of NIK. In turn, NIK phosphorylates and activates a dimeric IKKα complex. Active IKKα phosphorylates the p100 precursor protein, which is then processed to p52. NF-κB dimers containing p52 can then translocate to the nucleus to regulate gene expression.

The obligate intracellular pathogen *Toxoplasma gondii* infects humans and a broad range of other warm-blooded vertebrates (Pappas et al., 2009). Following oral infection, *T. gondii* rapidly disseminates in the organism to reach peripheral organs, including the central nervous system. Leukocytes infected by the parasite serve as *Trojan horses* aiding its dissemination (Courret et al., 2006; Lambert et al., 2006). *T. gondii* induces a migratory activation in mononuclear phagocytes, termed hypermigratory phenotype (Weidner and Barragan, 2014). In dendritic cells (DCs), macrophages and monocytes, this phenotype encompasses CCR7 upregulation with chemotactic responses, phagocyte maturation and upregulation of pro-inflammatory cytokine expression, such as Interleukin-12 (Ten Hoeve et al., 2022; Weidner et al., 2013).

From its intracellular replicative vacuole, *T. gondii* exports effector proteins derived from secretory organelles, such as dense granules (GRA), via the MYR secretory machinery for further translocation to the host cell cytosol and nucleus (Franco et al., 2016; Tomita et al., 2021). Several of these proteins modulate host cell signaling and a number have been implicated in the hypermigratory phenotype, such as the MYR-dependent p38 MAPK-activating effector GRA24 (Braun et al., 2013; Ten Hoeve et al., 2019), the chromatin remodeler-interacting effector GRA28 (Ten Hoeve et al., 2022; Ten Hoeve et al., 2024) and the MYR-independent NF-κB-activating effector GRA15 (Rosowski et al., 2011; Ten Hoeve et al., 2024).

Thus, NF-κB transcription factors are essential in resistance to *T. gondii* infection (Caamaño et al., 1999; Mason et al., 2004) and a central activator of canonical NF-κB signaling is GRA15 (Rosowski et al., 2011). GRA15 is highly polymorphic, differing drastically in size and function between different *T. gondii* strains and the type I strain RH expresses a truncated GRA15 form that lacks the capacity to activate a NF-κB reporter (Sangaré et al., 2019; Yang et al., 2013).

Here, we investigated NF-κB-driven transcriptional programs underlying the dissemination-associated hypermigratory phenotype in parasitized macrophages and found that this process depends on both canonical and non-canonical NF-κB signaling, implicating a central role for NIK.

## 2 Materials and methods

### 2.1 Ethical considerations

The Regional Animal Research Ethical Board, Stockholm, Sweden, approved experimental procedures in mice and protocols involving extraction of cells from mice (permit numbers 16403-2022 and 5.8.18-1393/2026), following proceedings described in EU legislation (Council Directive 2010/63/EU). All methods were carried out in accordance with relevant guidelines and regulations. All methods are reported in accordance with ARRIVE (Animal Research: Reporting of In Vivo Experiments) guidelines (https://arriveguidelines.org).

### 2.2 Mice

All experiments were performed using male and female C57BL/6NCrl mice (strain code 027, Charles River), aged 4 to 10 weeks, housed in a ventilated facility, provided with unrestricted access to tap water and food, and kept under a 12-hour light/dark cycle at a temperature of 20–22 °C.

### 2.3 Cell culture

Bone marrow-derived macrophages (BMDMs) were generated as previously described (Ten Hoeve et al., 2024). Briefly, cells from bone marrow of 4–10-week-old male or female C57BL/6NCrl mice (strain code 027, Charles River) were cultivated in RPMI 1640 (VWR) with 10% fetal bovine serum (FBS; HyClone), gentamicin (20 µg/mL; Sigma-Aldrich), and glutamine (2 mM), referred to as R10 medium, and supplemented with 20 ng/mL recombinant mouse GM-CSF. Strongly adherent cells were harvested on days 6–8 as BMDMs.

Human foreskin fibroblasts (HFF-1; American Type Culture Collection) were cultured in Dulbecco‘s modified Eagle’s medium, high glucose, (VWR) with 10% FBS (HyClone), gentamicin (20 µg/mL; Sigma-Aldrich), glutamine (2 mM), and HEPES (0.01 M), referred to as D10 medium.

SEAP-secreting NF-κB Reporter RAW 264.7 cells (RAW-BLUE; InvivoGen) were cultured in D10 medium.

### 2.4 Parasite culture

As previously described (Ten Hoeve et al., 2024), *T. gondii* tachyzoites, type I RH-LDM GFPS65T (RH), RH1-1 cLuc GFP^+^ (RH1-1), RH Δmyr1 cLuc GFP^+^ (RHΔmyr1), RH Δku80 and RH Δku80 Δgra24 (RH Δgra24) and type II PRU (PruΔhpt GFP+ (PRU A7)) (Barragan and Sibley, 2002; Boyle et al., 2007; Braun et al., 2013; Haddad et al., 2009; Kim et al., 2001; Kim et al., 2007; Wang et al., 2019), were maintained by serial 2-day passages in human foreskin fibroblast HFF-1 monolayers. Freshly egressed tachyzoites were used for all infections. All cell cultures used were periodically tested for mycoplasma and found to be negative.

### 2.5 Infection challenges

Carry-over from routine *T. gondii* culture to experiments was minimized by repeated washing of the freshly egressed tachyzoites before challenge with live tachyzoites. For all quantitative PCR (qPCR), western blot and NF-κB reporter activity experiments, BMDMs, HFF-1 and RAW-BLUE were challenged with freshly egressed *T. gondii* tachyzoites with indicated strains/lines and MOI for the indicated time. LPS was used at a final concentration of 10 ng/mL.

### 2.6 Inhibitors

When indicated, cells were treated with inhibitors Trametinib (1 µM, Selleckchem), BIRB 796 (10 µM, Calbiochem), JNK-IN-8 (3 µM, MedChemExpress), TPCA-1 (3 µM, MedChemExpress), JSH-23 (25 µM, MedChemExpress), Bortezomib (100 nM, MedChemExpress) or B022 (3 µM, MedChemExpress) or vehicle (DMSO), initiated 1 h prior to challenge, unless otherwise indicated.

### 2.7 CRISPR/Cas9-mediated gene knockout

Lentivirus for transduction was produced as previously reported (Ten Hoeve et al., 2019), with the following modifications. LentiX 293T cells (Clontech) were transfected with self-inactivating lentiviral vectors for expression of Cas9, conferring puromycin resistance and gRNA targeting *Map3k14* (pLentiCRISPR v2 Map3k14-1, sequence AGTATCGAGAAGAGGTCCAC; Genscript) or non-targeting gRNA (pLentiCRISPR v2 scrambled) and psPAX2 (12260, Addgene) packaging plasmid and pCMV-VSVg (8454, Addgene) envelope plasmid with Lipofectamine 2000 (Invitrogen). The resulting supernatant was harvested 24 and 48 h post-transfection. Recovered lentivirus-containing supernatants were centrifuged to eliminate cell debris and used immediately or aliquoted and kept at −80°C. RAW-BLUE cells transduced with lentivirus-containing supernatant in the presence of DEAE-dextran (10 μg/mL; Sigma) for 4 h followed by washing with D10 and cultured for 2 days. For selection, cells were subsequently treated with purocymin (4 μg/mL) for at least 10 days. Successful targeting of *Map3k14* was assessed by qPCR using primers designed to exploit the sensitivity of Taq polymerase to nucleotide mismatch at the primer 3′ end (Li et al., 2019). The resulting pools of proliferating cells were used for downstream experiments (**Figure S1**).

### 2.8 Quantitative PCR

Cells were cultured and challenged as indicated and lysed in Lysis buffer (Jena Bioscience). Total RNA was extracted according to the manufacturer’s protocol using the Total RNA Purification kit (Jena Bioscience) and then reverse transcribed with Maxima H Minus Reverse Transcriptase (Thermo Fisher). Real-time qPCR was performed with HotStart 2× SYBR Green qPCR Master Mix (APExBIO Technology), specific previously described forward and reverse primers (**Table S1**) at target-dependent concentrations (100–200 nM), and cDNA (10–30 ng) in a QuantStudio 5 System (Thermo Fisher) with ROX as a passive reference or LightCycler 480 (Roche). qPCR results were analyzed using the ΔCq method relative to Importin-8 (*Ipo8*) and TATA-binding protein (*Tbp*) as housekeeping genes.

### 2.9 Western blot

Cells were challenged as indicated, washed with PBS, and then lysed directly in Laemmli buffer for whole-cell lysates. Proteins were separated using 10% SDS-PAGE, blotted onto a PVDF membrane, and blocked (10% BSA in TBS/0.5% Tween-20) followed by incubation with primary and secondary antibodies: anti-GAPDH (RRID:AB_10806772, Millipore) and anti-p-IκBα Ser32/36 (5A5, RRID:AB_2267145, Cell Signaling Technology) and anti-mouse (Thermo Fisher, RRID:AB_1185566) or anti-rabbit (Cell Signaling Technology, RRID:AB_2099233) IgG-HRP in 5% BSA/0.5% Tween-20 in TBS. Proteins were revealed by means of enhanced chemiluminescence (GE Healthcare) in a BioRad ChemiDoc XRS+. Analysis was performed using ImageJ (NIH, MD, USA) and GelAnalyzer (23.1.1, www.gelanalyzer.com, Istvan Lazar Jr., PhD and Istvan Lazar Sr., PhD, CSc), using GAPDH as reference. For display, the contrast of images was enhanced with the ImageJ “enhance contrast” feature without pixel saturation.

### 2.10 Flow cytometry

BMDMs were challenged as indicated and stained with anti-CD86 antibody (eBioscience, RRID:AB_2663120) and live/dead far red stain (Thermo Fisher, cat# L34973). Staining was performed on fixed cells (2% PFA), blocked with anti-CD16/CD32 antibody (eBioscience, RRID:AB_467133), in FACS buffer (PBS/0.5% FBS/1 mM EDTA). Flow cytometry was performed on a BD LSRFortessa flow cytometer (BD Biosciences) and analyzed with FlowJo X (FlowJo LLC).

### 2.11 NF-κB reporter activity

RAW-BLUE macrophages were challenged as indicated. The culture supernatant was collected and SEAP activity was analyzed in the QUANTI-Blue assay (InvivoGen) according to the manufacturer’s instructions on a SpectraMax i3x Multi-Mode Microplate Reader (Molecular Devices) with SoftMax Pro 6.5.1 software (Molecular Devices).

### 2.12 Statistical analyses

All experiments were replicated to allow for statistical comparisons as stated for each experiment in the figure legends. The number of n denotes the number of independent experiments. Statistical analyses were performed with R, RStudio, and packages afex and lme4 (linear-mixed effects models) and emmeans (post-hoc tests). Hypothesis tests and inferential statistics used are indicated in the figure legends and were chosen based on experimental design, the hypothesis tested, the data distribution and which statistics were to be presented. Reported P-values from multiple comparisons were corrected with the Holm-Bonferroni method. Statistical significance is defined as P < 0.05.

## 3 Results

### 3.1 DC-like activation of macrophages by type I *T. gondii* (RH) involves NF-κB signaling

Infection of macrophages and monocytes by *T. gondii* leads to a migratory activation that encompasses the expression of DC-associated transcription factors and markers and the onset of CCR7-dependent chemotaxis (Ten Hoeve et al., 2022). In type II-infected macrophages, this activation heavily relies on the host transcription factor NF-κB and the *T. gondii* effector GRA15 (Rosowski et al., 2011; Ten Hoeve et al., 2024). However, in the type I strain RH, GRA15 is substantially truncated, reportedly rendering it unable to appreciably activate NF-κB (Rosowski et al., 2011; Yang et al., 2013). Strikingly, the RH strain induces macrophage migratory activation similar to type II strains (Ten Hoeve et al., 2022). We thus set out to elucidate the role of NF-κB in the migratory activation of RH-infected macrophages. We found that challenge of bone marrow-derived macrophages (BMDMs) with type I *T. gondii* (RH) led to phosphorylation of the IκBα, a crucial regulator of canonical NF-κB transcription factors (Dorrington and Fraser, 2019), alike type II *T. gondii* (PRU) and LPS (**Figure 1A** and **1B**). In contrast, challenge of macrophages with MOI-equivalent RH lysates did not replicate this response (**Figure 1B**). Like BMDMs, RH-challenged human foreskin fibroblasts (HFFs) exhibited detectable phospho-IκBα (**Figure 1C**), indicating the effects were not host cell-specific. Because this suggested that the canonical NF-κB pathway is activated in RH-infected cells, we sought to determine whether NF-κB is required for DC-like transcriptional activation in macrophages. In line with our recent findings (Ten Hoeve et al., 2022), BMDMs challenged with RH for 18h upregulated *Ccr7*, *Il12b*, *Zbtb46* and *Irf4* (**Figure 1D)**. An inhibitor of NF-κB nuclear translocation nearly abolished upregulation of *Ccr7, Il12b* and *Zbtb46*, but not *Irf4*, in a dose-dependent manner (**Figure 1D**). We conclude that NF-κB is activated in RH-challenged macrophages and plays a central role in the DC-like transcriptional activation of macrophages.

**Figure 1.**
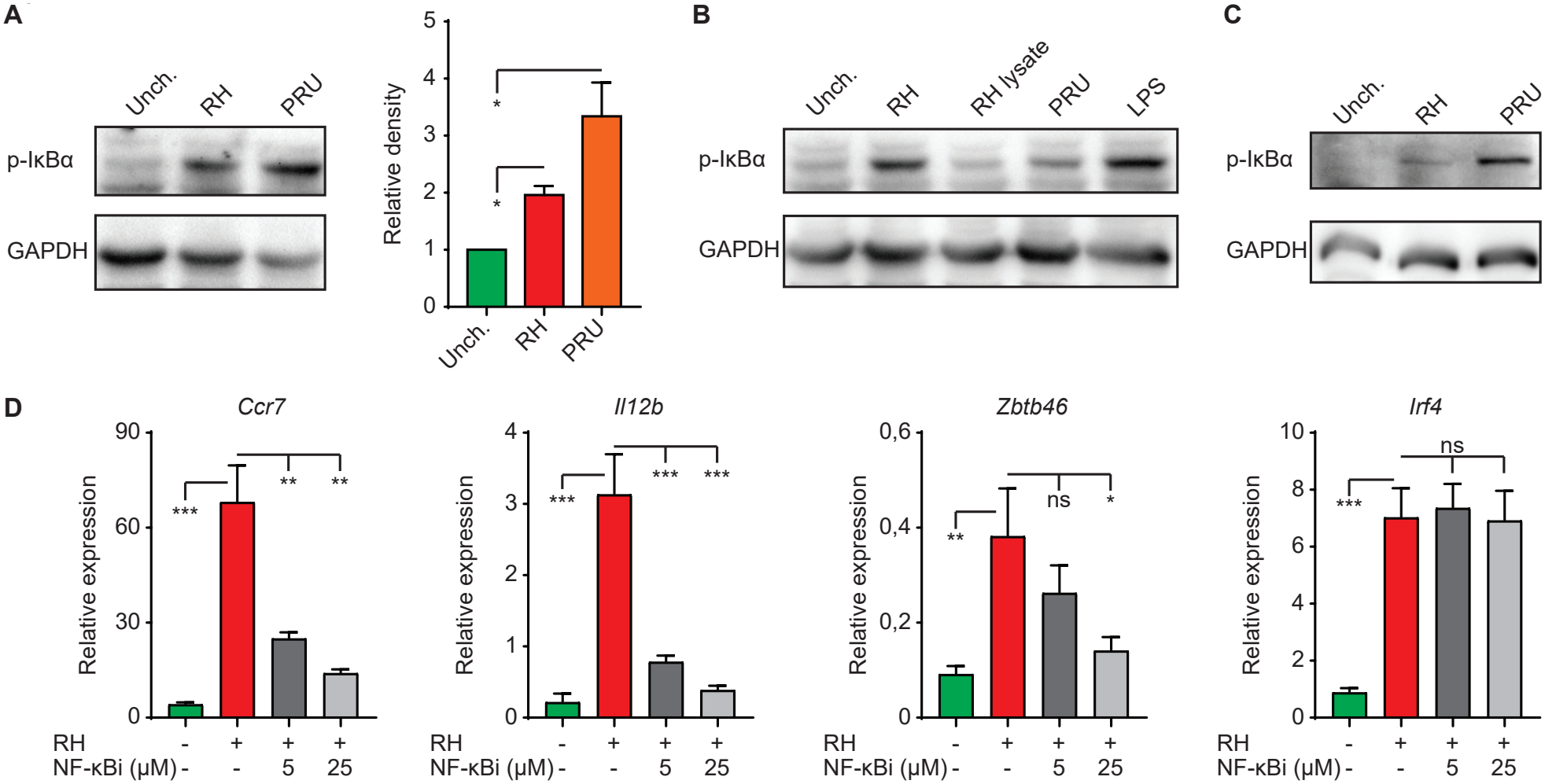
Type I *T. gondii* (RH) induces DC-like activation of macrophages NF-κB-dependently. **(A)** Western blot analysis of phospho-IκBα ser32/36 (p-IκBα) levels in BMDMs challenged for 5 h with freshly egressed type I (RH) or type II (PRU) *T. gondii* tachyzoites (MOI 3) or left unchallenged (unch.). The bar graph displays the relative density of specific phospho-IκBα signal relative to specific GAPDH signal (mean + SEM; n=5). **(B)** Western blot analysis of p-IκBα levels in BMDMs either challenged for 5 h with freshly egressed live or lysed *T. gondii* type I (RH) or live type II (PRU) tachyzoites or LPS (10 ng/mL) or left unchallenged (unch.). Representative blot of 2 (RH lysate) or ≥3 (other conditions) independent experiments is shown. **(C)** Western blot analysis of p-IκBα levels in HFFs challenged for 18 h with freshly egressed live *T. gondii* type I (RH) or live type II (PRU) tachyzoites or left unchallenged. **(D)** qPCR analyses of *Ccr7*, *Il12b*, *Zbtb46* and *Irf4* mRNA in BMDMs challenged for 18h with freshly egressed type I *T. gondii* tachyzoites (RH, MOI 2) in the presence or absence of JSH-23 (NF-κBi) at indicated concentrations. Displayed is expression relative to *Tbp* and *Ipo8* mRNA (2^−ΔCq^) as mean + SE (n=3). Statistical comparisons were made with Friedman and Holm-corrected post-hoc test (A) or linear-mixed effects model and Dunnett’s post-hoc tests (D; * p ≤ 0,05, ** p ≤ 0,01, *** p ≤ 0,001, ns p > 0,05).

### 3.2 NF-κB regulator phospho-IκBα levels in macrophages correlate with *T. gondii* (RH) challenge duration

Upon stimulation of cells with TNFα and IL-1α, phosphorylation of IκBα can occur within minutes (DiDonato et al., 1995). In murine embryonic fibroblasts infected with RH, phospho-IκBα localizes to the parasitophorous vacuole membrane in a time-dependent manner (Molestina and Sinai, 2005). To establish the kinetics of phospho-IκBα in macrophages challenged with RH, we performed a time course. While prominent phospho-IκBα was detected 30 min after LPS stimulation (**Figure 2A**), the induction of phospho-IκBα in RH-challenged macrophages became first appreciable > 2 h post-challenge, with a maintained increase over time (**Figure 2B** and **2C**). Because it has been reported that RH suppresses NF-κB activation by LPS (Shapira et al., 2002), we considered that the delayed induction of phospho-IκBα upon RH-challenge could be caused by inhibition upstream of IκBα. We found however, that BMDMs challenged for 1,5 h with RH showed similar phospho-IκBα responses to LPS as unchallenged cells (**Figure 2D**).

**Figure 2.**
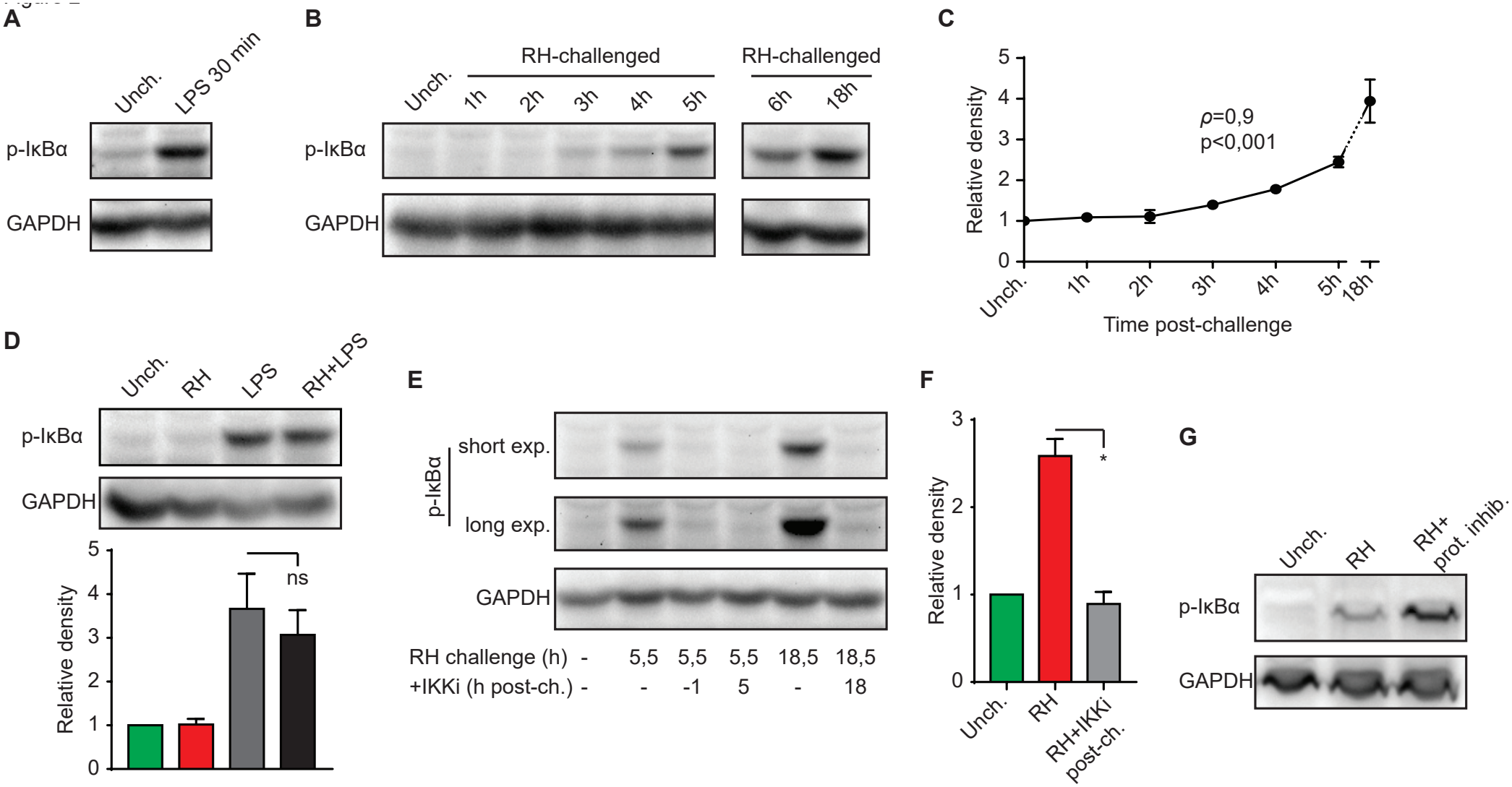
IKK-dependent phosphorylation of canonical NF-κB regulator IκBα correlates with *T. gondii* (RH) challenge duration. **(A)** Western blot analysis of phospho-IκBα ser32/36 (p-IκBα) levels in BMDMs challenged with LPS for 30 min or left unchallenged (unch.). Representative of 2 independent experiments. (**B)** and (**C**) Western blot analysis of p-IκBα levels in BMDMs challenged for the indicated times with freshly egressed *T. gondii* type I tachyzoites (RH, 1-6 h: MOI 3, 18 h: MOI 2) or left unchallenged (unch.). Representative blots (B) and densitometric analysis of p-IκBα relative to GAPDH signal (C, mean + SE) of 3 independent experiments are shown. Denoted are the Pearson’s correlation coefficient (*ρ*) and its’ p-value (C). **(D)** Western blot analysis of p-IκBα levels in BMDMs challenged with RH for 1,5 h (MOI 3, RH) or left unchallenged (unch.) and then challenged for 30 min with LPS (10 ng/mL, LPS or RH+LPS). Representative blots and densitometric analysis (n=3, mean + SE) are shown. **(E)** Western blot analysis of p-IκBα levels in BMDMs challenged with RH for indicated time cultured in the presence or absence of IKKβ inhibitor TPCA-1 (IKKi) added at the indicated time. Representative of 2 independent experiments. **(F)** Densitometric analysis of p-IκBα levels in BMDMs challenged with RH for 5,5 h with TPCA-1 (IKKi) added for the final 30 minutes as indicated, determined by western blot (n=3, mean + SE). **(G)** Western blot analysis of p-IκBα levels in BMDMs challenged with RH for 5,5 h with proteasome inhibitor Bortezomib (prot. inhib.) added for the final 30 minutes as indicated. Representative of 2 independent experiments. Statistical analyses were conducted with a Pearson’s correlation (B) or paired t-test (D, F; * p ≤ 0,05, ns p > 0,05).

Upon phosphorylation, IκBα is reportedly rapidly degraded, a requirement for the liberation of NF-κB (Krappmann et al., 1996). As phospho-IκBα levels increased over time in RH-challenged macrophages (**Figure 2B** and **2C**), we sought to establish the mechanisms which determine the maintained high levels of phospho-IκBα. BMDMs challenged with RH in the presence of IKKβ inhibitor displayed near baseline IκBα phosphorylation (**Figure 2E**). Similarly, addition of IKKβ inhibitor during the last 30 min of challenge reduced phospho-IκBα to near baseline levels (**Figure 2E** and **2F**), suggesting rapid turnover. In sharp contrast, addition of a 20S proteasome inhibitor during the last 30 min of challenge led to increased phospho-IκBα (**Figure 2G**). Jointly, the data indicate that phospho-IκBα levels in RH-challenged BMDMs correlate with challenge duration, with continuous IKK-dependent phosphorylation and proteasomal degradation.

### 3.3 Canonical NF-κB activation in *T. gondii*-challenged macrophages depends on NIK

Activation of non-canonical NF-κB signaling depends on accumulation of NIK and is therefore slow (Sun, 2010). In endothelial cells, activation of canonical NF-κB through NIK has been reported (Kucharzewska et al., 2019). As phospho-IκBα levels were correlated to time post-RH challenge in macrophages (**Figure 2D**), we hypothesized this could be due to non-canonical/canonical NF-κB pathway crosstalk. Therefore, we measured the effect of specific NIK inhibitor B022 (Ren et al., 2017) on phospho-IκBα in RH-challenged BMDMs. Notably, NIK inhibition strongly reduced phospho-IκBα levels (**Figure 3A**). In line with reduced canonical NF-κB pathway activity, NIK inhibition also significantly antagonized *Ccr7*, *Il12b*, *Zbtb46* and *Irf4* induction in RH-challenged BMDMs (**Figure 3B**). Finally, we found that NIK inhibition moderately reduced the induction of the co-stimulatory molecule CD86 (**Figure 3C**). To confirm the involvement of NIK, we used a CRISPR/Cas9 approach in RAW-BLUE macrophages, transducing with *Map3k14*-targeting lentivirus (NIK KO), resulting in an approximately 72% pool-wide knockdown of *Map3k14* levels compared with non-targeting (WT) lentivirus (**Figure S1**). RH-challenged NIK KO cells expressed significantly lower levels of phospho-IκBα and *Ccr7* than WT cells (**Figure 3D** and **3E**). These data suggest that transcriptional activation of macrophages depends on non-canonical/canonical NF-κB pathway crosstalk, leading to NF-κB activation.

**Figure 3.**
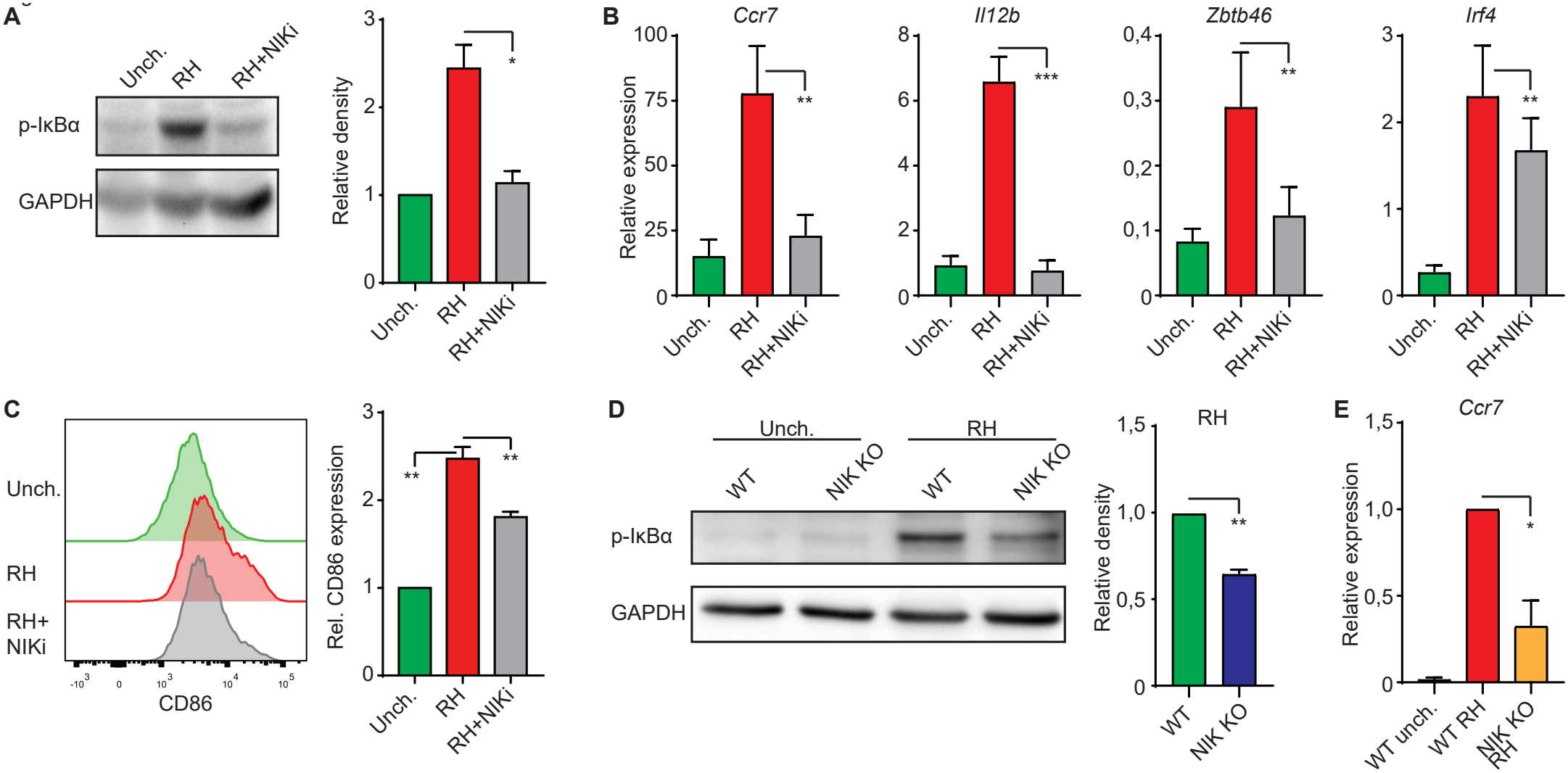
IκBα phosphorylation in *T. gondii* (RH)-challenged macrophages depends on NIK. (**A**) Western blot analysis of phospho-IκBα ser32/36 (p-IκBα) levels in BMDMs challenged with freshly egressed *T. gondii* type I tachyzoites (RH, MOI 3) for 5 h with and without B022 treatment (NIKi) or left unchallenged (unch.). Bar graph shows densitometric analysis (mean + SE, n=3). **(B)** qPCR analyses of *Ccr7*, *Il12b*, *Zbtb46* and *Irf4* mRNA relative to *Tbp* and *Ipo8* in BMDMs challenged for 18h with freshly egressed type I *T. gondii* tachyzoites (RH, MOI 2) in the presence or absence of NIK inhibitor B022 (NIKi). **(C)** Flow cytometric analysis of CD86 on BMDMs challenged with *T. gondii* type I tachyzoites (RH, MOI 1) for 18 h with and without B022 treatment (NIKi) or left unchallenged (unch.). For RH-challenged conditions, infected BMDMs (GFP^+^) are analyzed. Bar graph displays MeanFI of CD86 signal relative to unchallenged (mean + SE, n=3). **(D)** Western blot analysis of p-IκBα levels in RAW-BLUE macrophages, transduced with *Map3k14*-targeting (NIK KO) or non-targeting (WT) lentivirus, challenged with freshly egressed *T. gondii* type I tachyzoites (RH, MOI 3) or left unchallenged (unch.) for 18 h. Bar graph shows densitometric analysis of RH-challenged WT and NIK KO conditions (mean + SE, n=3). **(E)** qPCR analyses of *Ccr7* mRNA relative to *Tbp* and *Ipo8* in RAW-BLUE macrophages treated and challenged as in D, shown as relative to RH-challenged WT (mean + SE, n=3). Statistical analyses were conducted with paired t-tests (A, B, D) or a linear-mixed effects model and pairwise post-hoc test (C, E; * p ≤ 0,05, ** p ≤ 0,01, *** p ≤ 0,001).

### 3.4 Implication of the parasite´s MYR translocon in the activation of NF-κB signaling in macrophages

Several GRA effector proteins rely on the MYR secretory pathway for translocation to the host cell cytosol and nucleus (Franco et al., 2016; Tomita et al., 2021). A number of type II *T. gondii* GRA proteins are reportedly involved in NF-κB activation (Ihara et al., 2020; Thind et al., 2023). We therefore analyzed IκBα phosphorylation in BMDMs challenged with MYR1-deficient RH tachyzoites (RHΔ*myr1*). Notably, phospho-IκBα levels were significantly reduced in RHΔ*myr1*-challenged macrophages (**Figure 4A**). Having reported previously that p38 MAPK-activating protein GRA24 promotes expression of NF-κB target genes *Ccr7* and *I12b* (Ten Hoeve et al., 2024), we challenged BMDMs with RH tachyzoites lacking GRA24 (RHΔ*gra24*). Surprisingly, we found that RHΔ*gra24* and wild-type tachyzoites induced similar levels of phospho-IκBα (**Figure 4B**). Previously, we found that *Ccr7*, *Il12b*, *Zbtb46* and *Irf4* expression is enhanced by MEK1/2 (ERK1/2) inhibition in type II *T. gondii*-challenged macrophages (Ten Hoeve et al., 2024). We confirmed that also in RH-challenged BMDMs, MEK1/2 inhibition elevates *Ccr7*, *Il12b* and *Zbtb46* expression, unlike p38 MAPK or JNK inhibition (**Figure 4C** and **4D**). Notably, MEK1/2 inhibition also increased phospho-IκBα levels in RH-challenged macrophages (**Figure 4E**). We conclude that IκBα phosphorylation by type I *T. gondii* (RH) implicates the MYR translocon and, while not solely relying on MAPK p38 signaling via GRA24, is modulated by MEK1/2 (ERK1/2) signaling.

**Figure 4.**
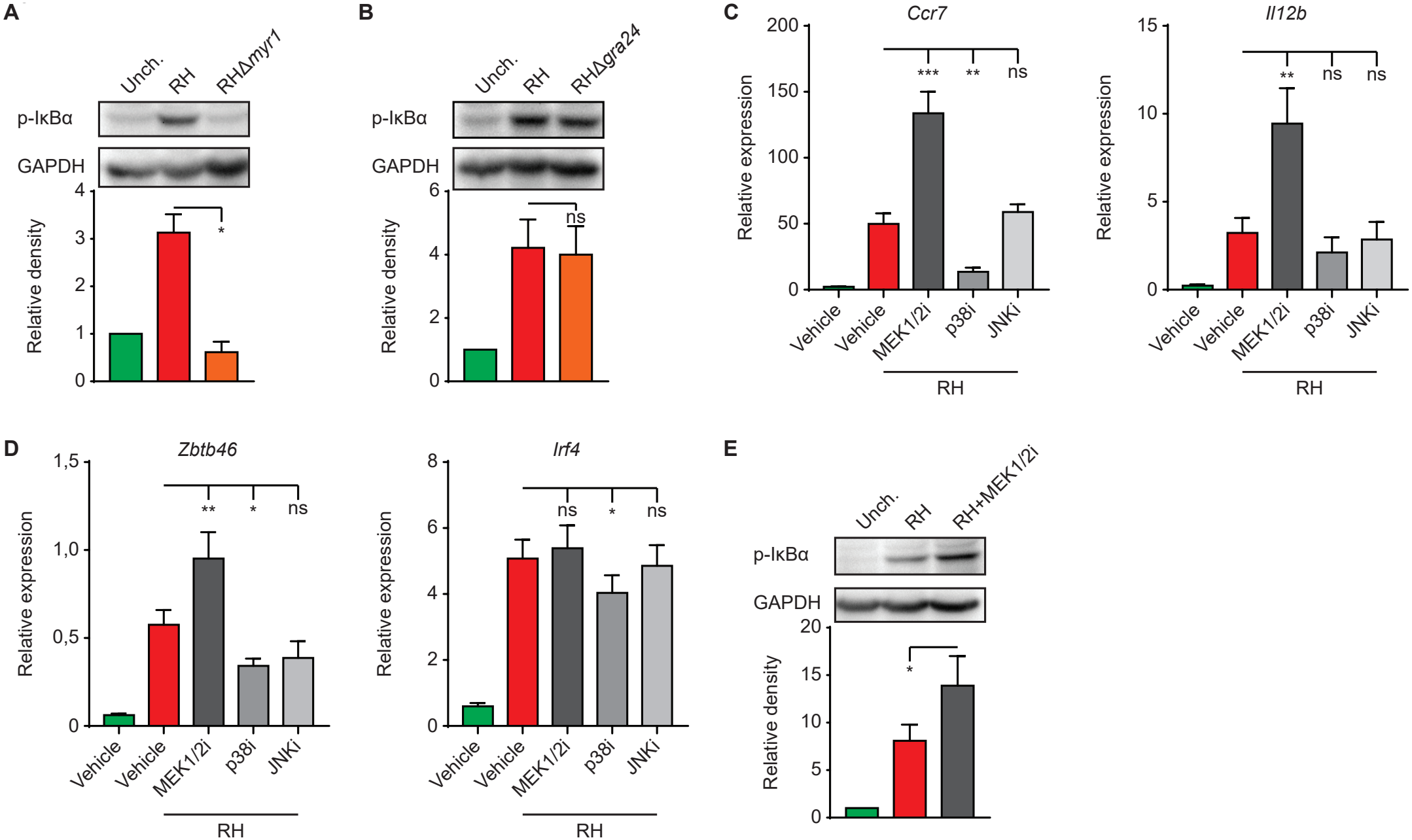
Implication of the MYR translocon in NF-κB activation in *T. gondii* (RH)-challenged macrophages. **(A)** Western blot analysis of phospho-IκBα ser32/36 (p-IκBα) levels in BMDMs challenged with wild-type (RH1-1, RH) or MYR1-deficienct (RHΔ*myr1*) *T. gondii* type I tachyzoites (MOI 3) or left unchallenged for 5 h (unch.). Bar graph shows densitometric analysis (mean + SE, n=3). **(B)** Western blot analysis of p-IκBα levels in BMDMs challenged with wild-type (RHΔ*ku80*, RH) or GRA24-deficienct (RHΔ*gra24*) *T. gondii* type I tachyzoites (MOI 3) or left unchallenged for 5 h. Bar graph shows densitometric analysis (mean + SE, n=3). **(C)** qPCR analyses of *Ccr7* and *Il12b* mRNA relative to *Tbp* and *Ipo8* in BMDMs treated with Trametinib (MEK1/2i), BIRB796 (p38i), JNK-IN-8 (JNKi) or vehicle and challenged for 18 h with type I *T. gondii* tachyzoites (RH, MOI 2) or left unchallenged. Displayed is relative expression (2^−ΔCq^) as mean + SE (n=5). **(D)** qPCR analyses of *Zbtb46* and *Irf4* as in (C). **(E)** Western blot analysis of p-IκBα levels in BMDMs treated with Trametinib (MEK1/2i) or vehicle (DMSO) and challenged with *T. gondii* type I tachyzoites (RH, MOI 2) or left unchallenged for 18h. Bar graph shows densitometric analysis (mean + SE, n=3). Statistical comparisons were made with paired t-tests (A, B) or linear-mixed effects model and Dunnett’s post-hoc tests (C, D, E; * p ≤ 0,05, ** p ≤ 0,01, *** p ≤ 0,001, ns p > 0,05).

### 3.5 Type II *T. gondii* (PRU) activates canonical NF-κB in a NIK-dependent manner

*T. gondii* strains differ significantly in their ability to activate canonical NF-κB (Rosowski et al., 2011; Yang et al., 2013). NF-κB activation by the type II strain PRU depends chiefly on GRA15, a MYR1-independent effector (Rosowski et al., 2011; Ten Hoeve et al., 2024; Yang et al., 2013). We therefore asked whether our finding of NIK-dependent NF-κB by RH extends to PRU. Indeed, PRU-challenge in the presence of NIK inhibitor significantly blunted upregulation of phospho-IκBα (**Figure 5A**). To determine the effect of NIK inhibition on NF-κB transcriptional activity induced by PRU, we turned to RAW-BLUE macrophages expressing a NF-κB activity reporter. While RH-challenge led to undetectable changes in NF-κB activity, PRU-challenge led to a pronounced increase in NF-κB activity (**Figure 5B** and **5C**). Inhibitors of NIK and NF-κB nuclear translocation significantly reduced the activity induced by PRU-challenge (**Figure 5C**). In line with these findings, PRU-challenged NIK KO RAW-BLUE macrophages expressed significantly lower levels of phospho-IκBα and *Ccr7* than WT cells (**Figure 5D** and **5E**). Finally, NF-κB activity upon PRU-challenge was significantly lower in NIK KO cells (**Figure 5F**). We therefore conclude that NIK is also implicated in PRU-induced NF-κB activation.

**Figure 5.**
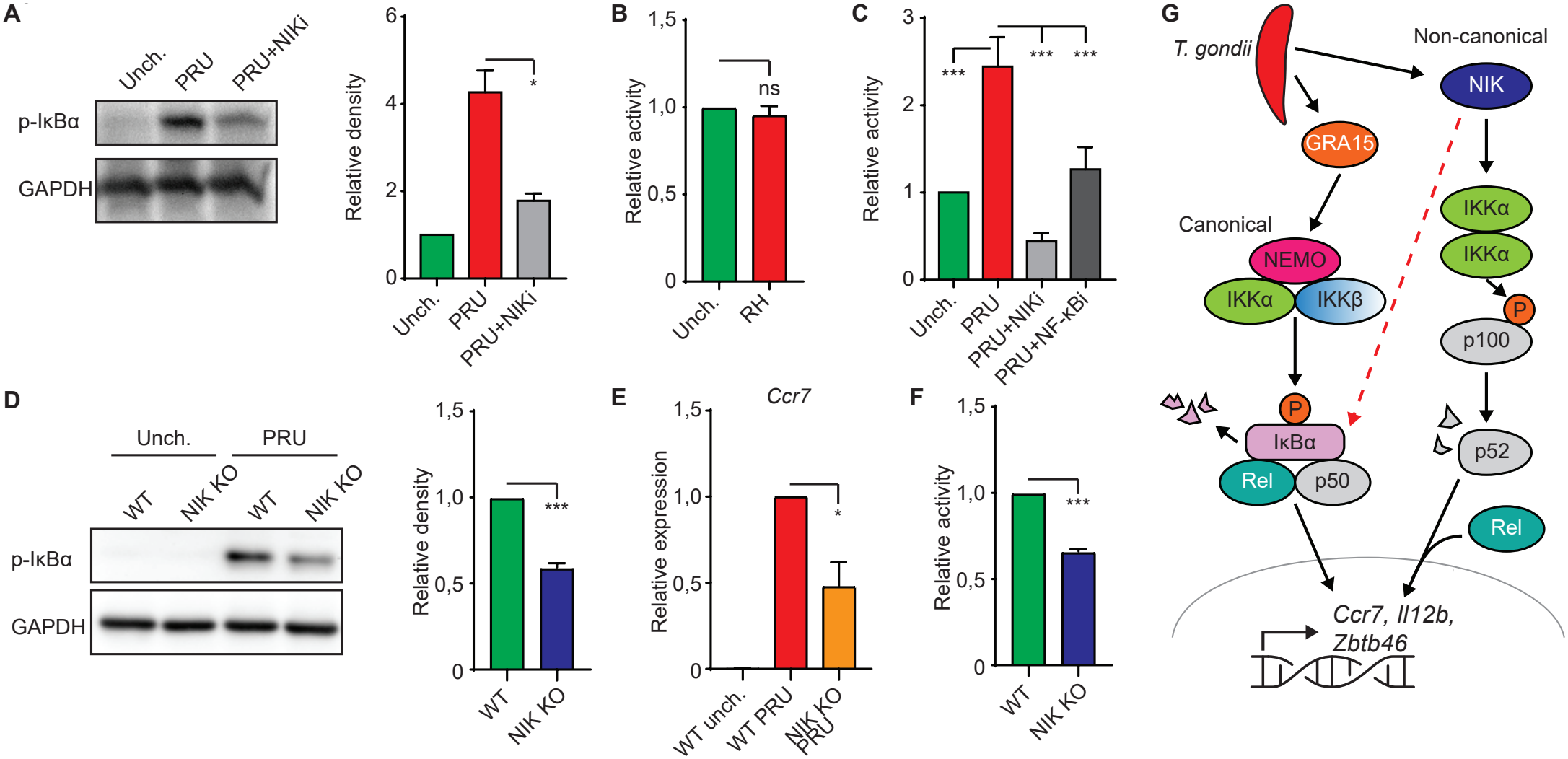
NF-κB activation in type II *T. gondii* (PRU) depends on NIK. **(A)** Western blot analysis of phospho-IκBα ser32/36 (p-IκBα) levels in BMDMs challenged with *T. gondii* type II tachyzoites (MOI 3) in the presence or absence of NIK inhibitor B022 (NIKi) or left unchallenged for 5 h. Bar graph shows densitometric analysis (mean + SE, n=3). **(B)** Analysis of NF-κB activity of RAW-BLUE macrophages challenged with type I *T. gondii* for 18 h (RH, MOI 2) or left unchallenged (unch.). Displayed is optical density relative to unchallenged (mean + SE, n=3). **(C)** Analysis of NF-κB activity of RAW-BLUE macrophages challenged with type II *T. gondii* (PRU, MOI 2) for 18 h in the presence or absence of NIK inhibitor B022 (NIKi) or NF-κB nuclear translocation inhibitor (NF-κBi) or left unchallenged (unch.). Displayed is optical density relative to unchallenged (mean + SE, n=4-5). **(D)** Western blot analysis of p-IκBα levels in RAW-BLUE macrophages, transduced with *Map3k14*-targeting (NIK KO) or non-targeting (WT) lentivirus, challenged with freshly egressed *T. gondii* type I tachyzoites (RH, MOI 3) or left unchallenged (unch.) for 18 h. Bar graph shows densitometric analysis of RH-challenged WT and NIK KO conditions relative to WT (mean + SE, n=3). **(E)** qPCR analyses of *Ccr7* mRNA in RAW-BLUE macrophages transduced and challenged as in D, shown as relative to PRU-challenged WT (mean + SE, n=3). **(F)** Analysis of NF-κB activity of RAW-BLUE macrophages transduced as in D and challenged with type II *T. gondii* (PRU, MOI 3) for 18 h. Displayed is optical density relative to unchallenged (mean + SE, n=5). **(G)** Hypothetical model for activation of NF-κB by *T. gondii*. The parasite-derived effector protein GRA15 activates canonical NF-κB signaling. In addition, activation of the canonical NF-κB pathway occurs via the non-canonical NF-κB-inducing kinase NIK. NF-κB activation induces expression of genes of the DC-like transcriptional program. Red dashed line denotes crosstalk between non-canonical and canonical NF-κB pathways. Statistical comparisons were made with paired t-tests (A, B, D, F) or a linear-mixed effects model and Dunnett’s post-hoc tests (C, E; * p ≤ 0,05, ** p ≤ 0,01, *** p ≤ 0,001, ns p > 0,05).

## 4 Discussion

Here, we identify a key role for the non-canonical NF-κB-inducing kinase NIK in the activation of *T. gondii*-infected macrophages. In this setting, we recently demonstrated that the dissemination-associated migratory and transcriptional activation of infected macrophages depends on NF-κB in type II *T. gondii* infections (Ten Hoeve et al., 2022; Ten Hoeve et al., 2024). Robust activation of NF-κB by type II *T. gondii* depends chiefly on the secreted effector protein GRA15 (Rosowski et al., 2011; Sangaré et al., 2019). In type I (RH) *T. gondii*, a premature stop codon in GRA15 leads to a loss of several TRAF binding sites required for NF-κB reporter activation (Sangaré et al., 2019). Consistently, several reports have indicated a lack of NF-κB activation or even NF-κB suppression by type I (RH) *T. gondii* (Robben et al., 2004; Sangaré et al., 2019; Shapira et al., 2002). A slight increase of nuclear NF-κB has also been reported in RH-infected fibroblasts, but not in macrophages (Rosowski et al., 2011). Here, we report that DC-like transcriptional activation in RH-challenged macrophages is dependent on NF-κB signaling. Moreover, we show that IκBα is phosphorylated in these macrophages, consistent with canonical NF-κB activation. This contrast with previous observations we consider this the result of different limitations and readouts of each experimental approach. Notably, in line with previous reports, we also were unable to detect significant changes in NF-κB reporter activation by type I (RH) *T. gondii* (**Figure 5B**).

We report that activation of canonical NF-κB signaling takes place in macrophages upon infection with type I and II *T. gondii* strains, in a manner dependent on NIK, a central component of the non-canonical NF-κB pathway (**Figure 5G**). Although consisting of independent signaling modules, evidence of crosstalk at different levels between the canonical and non-canonical NF-κB pathways has been accumulating (Banoth et al., 2015; Kucharzewska et al., 2019; Liang et al., 2025). Consistent with the notion that activation of the non-canonical pathway is slow and persistent (Sun, 2010), we find that IκBα phosphorylation levels correlate with challenge duration in RH-challenged macrophages. Importantly, NIK inhibition and knockout curtails the increased IκBα phosphorylation, indicating canonical activation by this component of the non-canonical NF-κB pathway. Surprisingly, the data show that also GRA15-competent type II *T. gondii* (PRU) utilizes NIK to activate canonical NF-κB. Both phosphorylation of IκBα and activation of an NF-κB reporter were significantly reduced by NIK inhibition. Thus, activation of NF-κB in the presence of endogenously expressed GRA15 relies, in part, on non-canonical pathway activation. Given the sustained nature of non-canonical NF-κB responses (Sun, 2010), we propose that they reinforce and prolong canonical NF-κB activation in infected macrophages.

The present findings provide insights into the molecular framework that orchestrates NF-κB signaling during macrophage migratory activation, primarily mediated by GRA15 but also strongly involving the concerted action of GRA15/16/18/24/28 (Ten Hoeve et al., 2024). Additionally, these effects are counter-regulated by the effector TEEGR (Braun et al., 2019; Ten Hoeve et al., 2024) and, it is plausible that additional effectors, such as TgIST, also contribute (Seo et al., 2024). A number of *T. gondii* type II GRA proteins have been reported to contribute to NF-κB activation (Ihara et al., 2020; Thind et al., 2023). The apparent redundancy among effectors, together with the opposing activities of additional effectors, suggests that *T. gondii* tightly regulates this central signaling pathway. It is reasonable to speculate that such redundancy may ensure regulatory robustness, also supported by a comparable cooperative regulation of IFN-γ responses by parasite effectors (Henry et al., 2024). The data are in line with recently reported cooperative activation of NF-κB by several effectors (Berg et al., 2026), together further providing mechanistic insight. Effector diversification may therefore represent a flexible strategy that enables stringent control while promoting evolutionary adaptability across multiple host species, ultimately facilitating colonization with minimal pathology.

A number of parasite effectors responsible for non-canonical NF-κB activation in *T. gondii* (RH) infection of fibroblasts have been identified (Berg et al., 2026), warranting further investigation to establish generalizability. The data establish that NF-κB activation in GRA15-deficient RH-challenged macrophages is MYR-dependent, indicating secretion via the MYR translocon. Having previously established a critical role for NF-κB and CCR7 upregulation in induction of dissemination-associated hypermigration in parasitized macrophages (Ten Hoeve et al., 2022; Ten Hoeve et al., 2024), the data further show that for both the GRA15-deficient type I RH strain and the GRA15-competent type II PRU strain, the transcriptional induction depends on canonical and non-canonical NF-κB pathways, highlighting a pivotal role for NIK.

## 7 Acknowledgments

We are thankful to Drs. Jeroen Saeij and Ali Hakimi for parasite lines and Dr. Nelson Gekara for the reporter cell line.

## 9 Figures

**Figure S1.** CRISPR/Cas9 approach. **(A)** Diagram depicting the relative positions of the gRNA and qPCR primers designed to target Map3k14 and verify disruption, respectively, related to the *Map3k14* locus. **(B)** qPCR analysis of *Map3k14* relative to *Ipo8* mRNA in RAW-BLUE cell pools transduced with *Map3k14*-targeting (NIK KO) or non-targeting (WT) lentivirus. Statistical analysis were conducted with a paired t-test (** p ≤ 0,01).

**Table S1.**
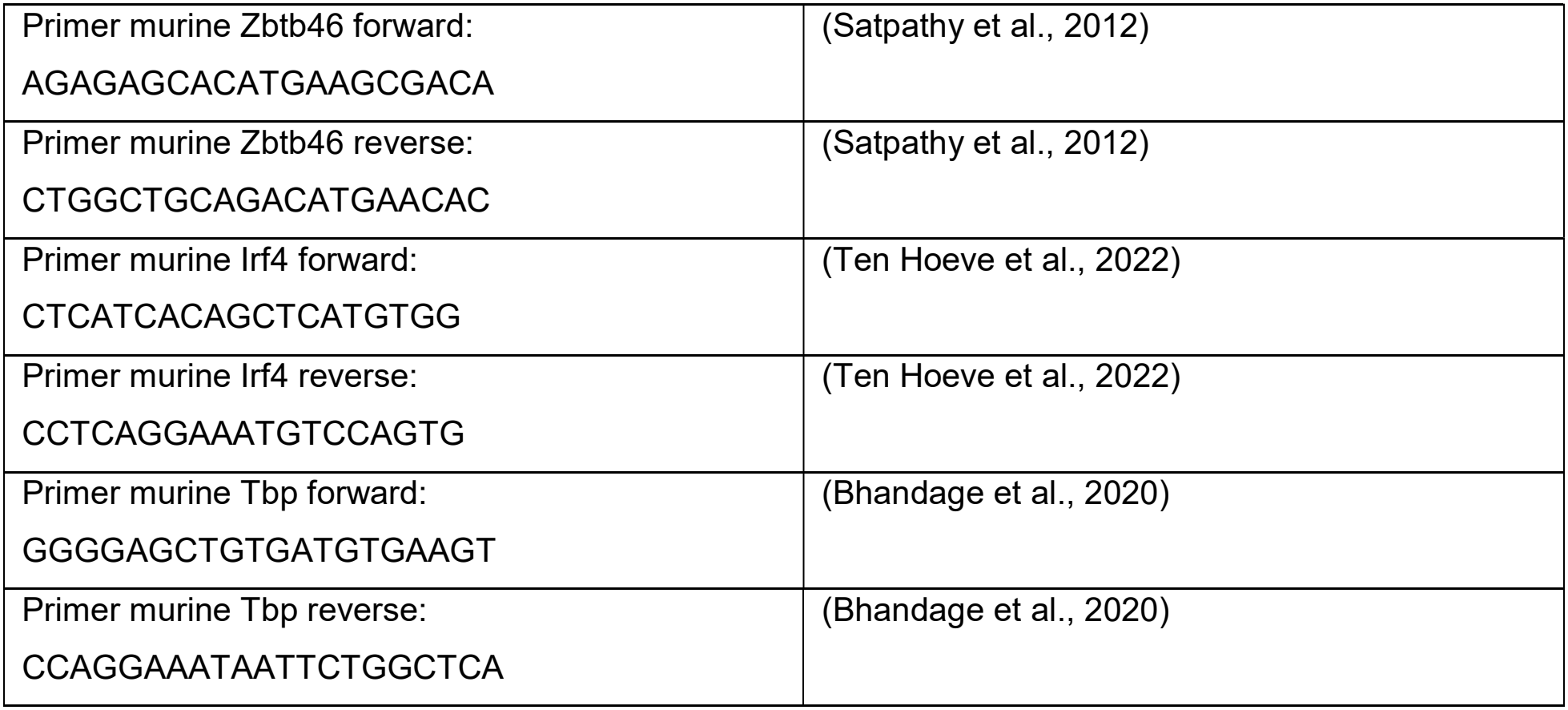
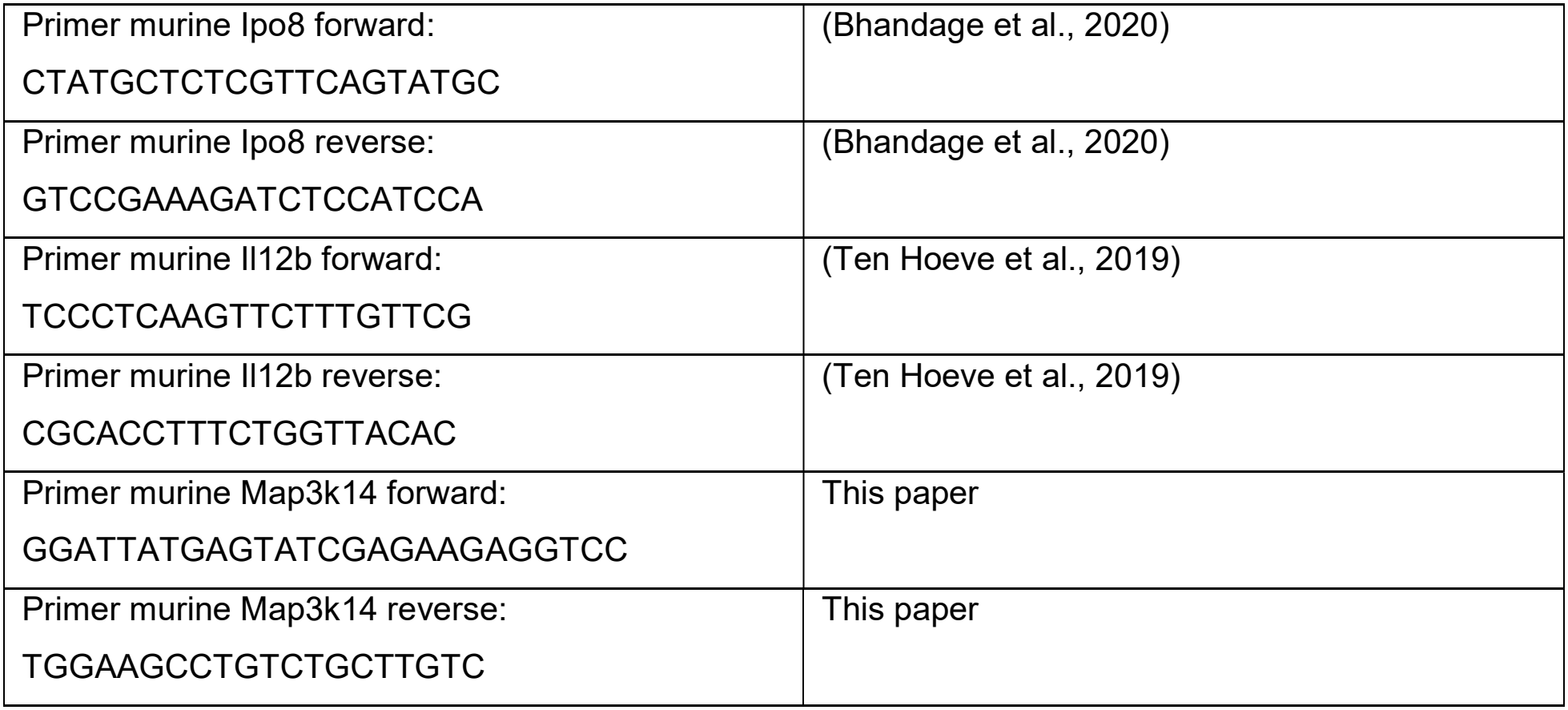
Oligonucleotides.

## References

1. Austermann, J., J. Roth, and K. Barczyk-Kahlert. 2022. The Good and the Bad: Monocytes’ and Macrophages’ Diverse Functions in Inflammation. Cells 11:

2. Banoth, B., B. Chatterjee, B. Vijayaragavan, M.V. Prasad, P. Roy, and S. Basak. 2015. Stimulus-selective crosstalk via the NF-κB signaling system reinforces innate immune response to alleviate gut infection. eLife 4:

3. Barragan, A., and L.D. Sibley. 2002. Transepithelial migration of Toxoplasma gondii is linked to parasite motility and virulence. The Journal of experimental medicine 195:1625–1633.

4. Berg, K., M.W. Panas, S.P. Kurup, J.C. Boothroyd, and A. Rosenberg. 2026. A suite of eight Toxoplasma gondii effectors cooperates to activate the non-canonical NF-κB pathway. mBio 17:e0165226.

5. Bhandage, A.K., G.C. Olivera, S. Kanatani, E. Thompson, K. Loré, M. Varas-Godoy, and A. Barragan. 2020. A motogenic GABAergic system of mononuclear phagocytes facilitates dissemination of coccidian parasites. eLife 9:

6. Boyle, J.P., J.P. Saeij, and J.C. Boothroyd. 2007. Toxoplasma gondii: inconsistent dissemination patterns following oral infection in mice. Experimental parasitology 116:302–305.

7. Braun, L., M.P. Brenier-Pinchart, P.M. Hammoudi, D. Cannella, S. Kieffer-Jaquinod, J. Vollaire, V. Josserand, B. Touquet, Y. Couté, I. Tardieux, A. Bougdour, and M.A. Hakimi. 2019. The Toxoplasma effector TEEGR promotes parasite persistence by modulating NF-κB signalling via EZH2. Nat Microbiol 4:1208–1220.

8. Braun, L., M.P. Brenier-Pinchart, M. Yogavel, A. Curt-Varesano, R.L. Curt-Bertini, T. Hussain, S. Kieffer-Jaquinod, Y. Coute, H. Pelloux, I. Tardieux, A. Sharma, H. Belrhali, A. Bougdour, and M.A. Hakimi. 2013. A Toxoplasma dense granule protein, GRA24, modulates the early immune response to infection by promoting a direct and sustained host p38 MAPK activation. The Journal of experimental medicine 210:2071–2086.

9. Caamaño, J., J. Alexander, L. Craig, R. Bravo, and C.A. Hunter. 1999. The NF-κB family member RelB is required for innate and adaptive immunity to *Toxoplasma gondii*. Journal of immunology (Baltimore, Md.: 1950) 163:4453–4461.

10. Courret, N., S. Darche, P. Sonigo, G. Milon, D. Buzoni-Gatel, and I. Tardieux. 2006. CD11c– and CD11b-expressing mouse leukocytes transport single Toxoplasma gondii tachyzoites to the brain. Blood 107:309–316.

11. DiDonato, J.A., F. Mercurio, and M. Karin. 1995. Phosphorylation of I kappa B alpha precedes but is not sufficient for its dissociation from NF-kappa B. Molecular and cellular biology 15:1302–1311.

12. Dorrington, M.G., and I.D.C. Fraser. 2019. NF-κB Signaling in Macrophages: Dynamics, Crosstalk, and Signal Integration. Frontiers in immunology 10:705.

13. Franco, M., M.W. Panas, N.D. Marino, M.C. Lee, K.R. Buchholz, F.D. Kelly, J.J. Bednarski, B.P. Sleckman, N. Pourmand, and J.C. Boothroyd. 2016. A Novel Secreted Protein, MYR1, Is Central to Toxoplasma’s Manipulation of Host Cells. mBio 7:e02231–02215.

14. Haddad, E.A., L.K. Senger, and F. Takei. 2009. An accessory role for B cells in the IL-12-induced activation of resting mouse NK cells. Journal of immunology (Baltimore, Md.: 1950) 183:3608–3615.

15. Henry, B., A.J. Phillips, L.D. Sibley, and A. Rosenberg. 2024. A combination of four Toxoplasma gondii nuclear-targeted effectors protects against interferon gamma-driven human host cell death. mBio 15:e0212424.

16. Ihara, F., R.M. Fereig, Y. Himori, K. Kameyama, K. Umeda, S. Tanaka, R. Ikeda, M. Yamamoto, and Y. Nishikawa. 2020. Toxoplasma gondii Dense Granule Proteins 7, 14, and 15 Are Involved in Modification and Control of the Immune Response Mediated via NF-κB Pathway. Frontiers in immunology 11:1709.

17. Kim, K., M.S. Eaton, W. Schubert, S. Wu, and J. Tang. 2001. Optimized expression of green flourescent protein in *Toxoplasma gondii* using thermostable green flourescent protein mutants. Mol. Biochem. Parasitol. 113:309–313.

18. Kim, S.K., A.E. Fouts, and J.C. Boothroyd. 2007. Toxoplasma gondii dysregulates IFN-gamma-inducible gene expression in human fibroblasts: insights from a genome-wide transcriptional profiling. Journal of immunology (Baltimore, Md.: 1950) 178:5154–5165.

19. Krappmann, D., F.G. Wulczyn, and C. Scheidereit. 1996. Different mechanisms control signal-induced degradation and basal turnover of the NF-kappaB inhibitor IkappaB alpha in vivo. The EMBO journal 15:6716–6726.

20. Kucharzewska, P., C.X. Maracle, K.C.M. Jeucken, J.P. van Hamburg, E. Israelsson, M. Furber, S.W. Tas, and H.K. Olsson. 2019. NIK-IKK complex interaction controls NF-κB-dependent inflammatory activation of endothelium in response to LTβR ligation. Journal of cell science 132:

21. Lambert, H., N. Hitziger, I. Dellacasa, M. Svensson, and A. Barragan. 2006. Induction of dendritic cell migration upon Toxoplasma gondii infection potentiates parasite dissemination. Cellular microbiology 8:1611–1623.

22. Li, B., N. Ren, L. Yang, J. Liu, and Q. Huang. 2019. A qPCR method for genome editing efficiency determination and single-cell clone screening in human cells. Scientific reports 9:18877.

23. Liang, X., A. Nagarajan, J. Du, K. Bogdanov, T. Wang, Y. Scolnik, and D. Wallach. 2025. Limited activation interdependence and differing patterns of the in vivo effects of IKK1 and IKK2 downstream of NIK. Cell reports 44:116404.

24. Mason, N.J., H.C. Liou, and C.A. Hunter. 2004. T cell-intrinsic expression of c-Rel regulates Th1 cell responses essential for resistance to Toxoplasma gondii. Journal of immunology (Baltimore, Md.: 1950) 172:3704–3711.

25. Molestina, R.E., and A.P. Sinai. 2005. Host and parasite-derived IKK activities direct distinct temporal phases of NF-kappaB activation and target gene expression following Toxoplasma gondii infection. Journal of cell science 118:5785–5796.

26. Mussbacher, M., M. Salzmann, C. Brostjan, B. Hoesel, C. Schoergenhofer, H. Datler, P. Hohensinner, J. Basílio, P. Petzelbauer, A. Assinger, and J.A. Schmid. 2019. Cell Type-Specific Roles of NF-κB Linking Inflammation and Thrombosis. Frontiers in immunology 10:85.

27. Pappas, G., N. Roussos, and M.E. Falagas. 2009. Toxoplasmosis snapshots: global status of Toxoplasma gondii seroprevalence and implications for pregnancy and congenital toxoplasmosis. International journal for parasitology 39:1385–1394.

28. Ren, X., X. Li, L. Jia, D. Chen, H. Hou, L. Rui, Y. Zhao, and Z. Chen. 2017. A small-molecule inhibitor of NF-κB-inducing kinase (NIK) protects liver from toxin-induced inflammation, oxidative stress, and injury. FASEB journal: official publication of the Federation of American Societies for Experimental Biology 31:711–718.

29. Rieckmann, J.C., R. Geiger, D. Hornburg, T. Wolf, K. Kveler, D. Jarrossay, F. Sallusto, S.S. Shen-Orr, A. Lanzavecchia, M. Mann, and F. Meissner. 2017. Social network architecture of human immune cells unveiled by quantitative proteomics. Nature immunology 18:583–593.

30. Robben, P.M., D.G. Mordue, S.M. Truscott, K. Takeda, S. Akira, and L.D. Sibley. 2004. Production of IL-12 by macrophages infected with Toxoplasma gondii depends on the parasite genotype. Journal of immunology (Baltimore, Md.: 1950) 172:3686–3694.

31. Rosowski, E.E., D. Lu, L. Julien, L. Rodda, R.A. Gaiser, K.D. Jensen, and J.P. Saeij. 2011. Strain-specific activation of the NF-kappaB pathway by GRA15, a novel Toxoplasma gondii dense granule protein. The Journal of experimental medicine 208:195–212.

32. Sangaré, L.O., N. Yang, E.K. Konstantinou, D. Lu, D. Mukhopadhyay, L.H. Young, and J.P.J. Saeij. 2019. Toxoplasma GRA15 Activates the NF-κB Pathway through Interactions with TNF Receptor-Associated Factors. mBio 10:

33. Satpathy, A.T., W. Kc, J.C. Albring, B.T. Edelson, N.M. Kretzer, D. Bhattacharya, T.L. Murphy, and K.M. Murphy. 2012. Zbtb46 expression distinguishes classical dendritic cells and their committed progenitors from other immune lineages. The Journal of experimental medicine 209:1135–1152.

34. Seo, S.-H., J.-E. Lee, D.-W. Ham, and E.-H. Shin. 2024. Toxoplasma gondii IST suppresses inflammatory and apoptotic responses by inhibiting STAT1-mediated signaling in IFN-γ/TNF-α-stimulated hepatocytes. PHD 62:30-41.

35. Shapira, S., K. Speirs, A. Gerstein, J. Caamano, and C.A. Hunter. 2002. Suppression of NF-kappaB activation by infection with Toxoplasma gondii. The Journal of infectious diseases 185 Suppl 1:S66–72.

36. Sun, S.C. 2010. Controlling the fate of NIK: a central stage in noncanonical NF-kappaB signaling. Sci Signal 3:pe18.

37. Sun, S.C. 2017. The non-canonical NF-κB pathway in immunity and inflammation. Nat Rev Immunol 17:545–558.

38. Ten Hoeve, A.L., L. Braun, M.E. Rodriguez, G.C. Olivera, A. Bougdour, L. Belmudes, Y. Couté, J.P.J. Saeij, M.A. Hakimi, and A. Barragan. 2022. The Toxoplasma effector GRA28 promotes parasite dissemination by inducing dendritic cell-like migratory properties in infected macrophages. Cell host & microbe 30:1570–1588.e1577.

39. Ten Hoeve, A.L., M.A. Hakimi, and A. Barragan. 2019. Sustained Egr-1 Response via p38 MAP Kinase Signaling Modulates Early Immune Responses of Dendritic Cells Parasitized by Toxoplasma gondii. Frontiers in cellular and infection microbiology 9:349.

40. Ten Hoeve, A.L., M.E. Rodriguez, M. Säflund, V. Michel, L. Magimel, A. Ripoll, T. Yu, M.A. Hakimi, J.P.J. Saeij, D.M. Ozata, and A. Barragan. 2024. Hypermigration of macrophages through the concerted action of GRA effectors on NF-κB/p38 signaling and host chromatin accessibility potentiates Toxoplasma dissemination. mBio e0214024.

41. Thind, A.C., C.M. Mota, A.P.N. Gonçalves, J. Sha, J.A. Wohlschlegel, T.W.P. Mineo, and P.J. Bradley. 2023. The Toxoplasma gondii effector GRA83 modulates the host’s innate immune response to regulate parasite infection. mSphere 8:e0026323.

42. Tomita, T., R.B. Guevara, L.M. Shah, A.Y. Afrifa, and L.M. Weiss. 2021. Secreted Effectors Modulating Immune Responses to Toxoplasma gondii. Life (Basel, Switzerland) 11:

43. Wang, Y., K.M. Cirelli, P.D.C. Barros, L.O. Sangaré, V. Butty, M.A. Hassan, P. Pesavento, A. Mete, and J.P.J. Saeij. 2019. Three Toxoplasma gondii Dense Granule Proteins Are Required for Induction of Lewis Rat Macrophage Pyroptosis. mBio 10:

44. Weidner, J.M., and A. Barragan. 2014. Tightly regulated migratory subversion of immune cells promotes the dissemination of Toxoplasma gondii. International journal for parasitology 44:85–90.

45. Weidner, J.M., S. Kanatani, M.A. Hernandez-Castaneda, J.M. Fuks, B. Rethi, R.P. Wallin, and A. Barragan. 2013. Rapid cytoskeleton remodelling in dendritic cells following invasion by Toxoplasma gondii coincides with the onset of a hypermigratory phenotype. Cellular microbiology 15:1735–1752.

46. Yang, N., A. Farrell, W. Niedelman, M. Melo, D. Lu, L. Julien, G.T. Marth, M.J. Gubbels, and J.P. Saeij. 2013. Genetic basis for phenotypic differences between different Toxoplasma gondii type I strains. BMC genomics 14:467.

